# The oral microbiome maps distinct functional and structural dimensions of vascular health

**DOI:** 10.64898/2026.12.14.773856

**Authors:** Haochen Xue, Sibei Chen, Anastasia Godneva, Jionglong Su, Sifan Song, Huifa Li, Yulong Li, Kaiyu Liang, Xinlin Zhuang, Xufan Fan, Eran Segal, Imran Razzak

## Abstract

The oral microbiome has been linked to cardiovascular disease, but how its associations vary across vascular function and structure is unclear. Here we show, in a cross-sectional analysis of oral metagenomes and 34 vascular phenotypes in 8,772 participants of the Human Phenotype Project, that these associations are phenotype-specific. We identified 468 strain, 187,914 gene-family and 759 pathway associations. Strain associations centred on femoral–ankle pulse wave velocity and diastolic blood pressure, whereas gene-family and pathway associations centred on pulse rate. Left–right effect estimates were more concordant for pulse wave velocity (*ρ* = 0.91–0.95) than for carotid intima–media thickness (*ρ* = 0.24–0.61), and haemodynamic associations persisted from supine rest to standing. After adjustment for oral-health status, 67–76% of associations remained significant. Genus-level comparison with NHANES supported selected associations with systolic blood pressure and pulse rate. These results map oral microbial candidates for longitudinal and experimental follow-up.

## 1 Introduction

Cardiovascular disease remains a leading cause of mortality worldwide [1]. The oral microbiome, the second-largest microbial community in the human body, contributes to oral ecological homeostasis [2]. Its composition has also been associated with cardiovascular conditions, including hypertension, atherosclerosis, coronary artery disease and stroke [3–5].

Beyond associations with clinical cardiovascular disease, the oral microbiome has also been linked to quantitative measures of vascular health. In postmenopausal women, specific oral bacteria have been associated with blood pressure and the subsequent development of hypertension [6]. In middle-aged men, oral microbial diversity and composition have been associated with carotid intima–media thickness [7]. Differences in salivary microbial composition have also been reported between individuals with and without carotid atherosclerosis [8].

However, previous studies have generally examined a limited range of vascular phenotypes, such as blood pressure or carotid intima–media thickness. This limits systematic comparisons across complementary measures of vascular function and structure within the same population. In addition, many of these studies have used 16S rRNA gene sequencing, which offers limited taxonomic resolution and does not directly measure gene-family or pathway abundance [6–8]. Consequently, it remains unclear which oral microbial associations are shared across vascular phenotypes and which differ between measures of vascular function and structure. Addressing this question requires taxonomic and functional microbiome profiles alongside standardized vascular measurements within the same population.

To characterize oral microbiome associations across vascular function and structure, we conducted a cross-sectional analysis of 8,772 participants in the Human Phenotype Project (HPP), a large-scale deep-phenotyping cohort [9]. We integrated oral metagenomic profiles with 34 vascular health phenotypes across four domains: peripheral vascular function, postural haemodynamics, carotid arterial structure and retinal microvascular architecture. Using a microbiome-wide association study (MWAS) framework [10], we examined strain-, gene-family- and pathway-level associations across these phenotypes. We compared association patterns across vascular domains, assessed left–right concordance and examined persistence across supine and post-standing measurements. We also evaluated the robustness of these associations to additional adjustment for oral-health status. Together, these analyses map shared and phenotype-specific oral microbial associations across vascular structure and function.

## 2 Results

### 2.1 Study cohort and research design

The study cohort comprised 8,772 participants from the Human Phenotype Project (HPP). Oral samples, vascular measurements and covariate data were collected at the same visit. Participant characteristics and representative vascular measurements are summarized in Table 1.

**Table 1.** Participant characteristics and representative vascular health phenotypes, overall and by sex. Values are mean (s.d.).

| **Characteristic or vascular phenotype** |  | **All** | **Male** | **Female** |
|  |  | *N* = 8,772 | *n* = 4,198 (47.9%) | *n* = 4,574 (52.1%) |
|---|---|---|---|---|
| **Participant characteristics** |  |  |  |  |
| Age (years) |  | 52.10 (7.91) | 51.73 (7.88) | 52.44 (7.93) |
| **Peripheral vascular function** |  |  |  |  |
| Femoral–ankle PWV (m s<sup>−1</sup>) | Left | 8.066 (1.750) | 8.606 (1.661) | 7.574 (1.682) |
|  | Right | 8.047 (1.798) | 8.656 (1.737) | 7.489 (1.668) |
| Ankle–brachial index | Left | 1.128 (0.140) | 1.162 (0.135) | 1.097 (0.137) |
|  | Right | 1.126 (0.145) | 1.162 (0.136) | 1.092 (0.144) |
| **Postural haemodynamics** |  |  |  |  |
| Systolic blood pressure (mmHg) | Supine | 119.256 (14.930) | 125.270 (13.178) | 113.880 (14.344) |
|  | Standing, 1 min | 116.915 (15.886) | 123.321 (14.468) | 111.176 (14.875) |
|  | Standing, 3 min | 117.697 (15.476) | 123.791 (14.089) | 112.229 (14.599) |
| **Carotid arterial structure** |  |  |  |  |
| Carotid intima–media thickness (mm) | Left | 0.609 (0.122) | 0.616 (0.132) | 0.602 (0.111) |
|  | Right | 0.576 (0.111) | 0.575 (0.114) | 0.576 (0.107) |
| **Retinal microvascular architecture** |  |  |  |  |
| Vessel density | Combined | 0.080 (0.006) | 0.080 (0.006) | 0.080 (0.007) |
| Fractal dimension | Combined | 1.544 (0.018) | 1.547 (0.017) | 1.541 (0.018) |
| Tortuosity density | Combined | 0.653 (0.023) | 0.650 (0.022) | 0.655 (0.024) |

The 34 vascular phenotypes spanned four domains: peripheral vascular function (8), postural haemodynamics (12), carotid arterial structure (2) and retinal microvascular architecture (12). Peripheral vascular and carotid assessments included bilateral measurements. Postural haemodynamic measures comprised blood pressure and pulse rate during seated, supine and post-standing stages, whereas retinal measures captured vessel width, density, fractal dimension and tortuosity density for combined vessels, arteries and veins (Fig. 1; Methods). Detailed distributions of all 34 phenotypes are provided in Extended Data Table 1.

**Fig. 1.**
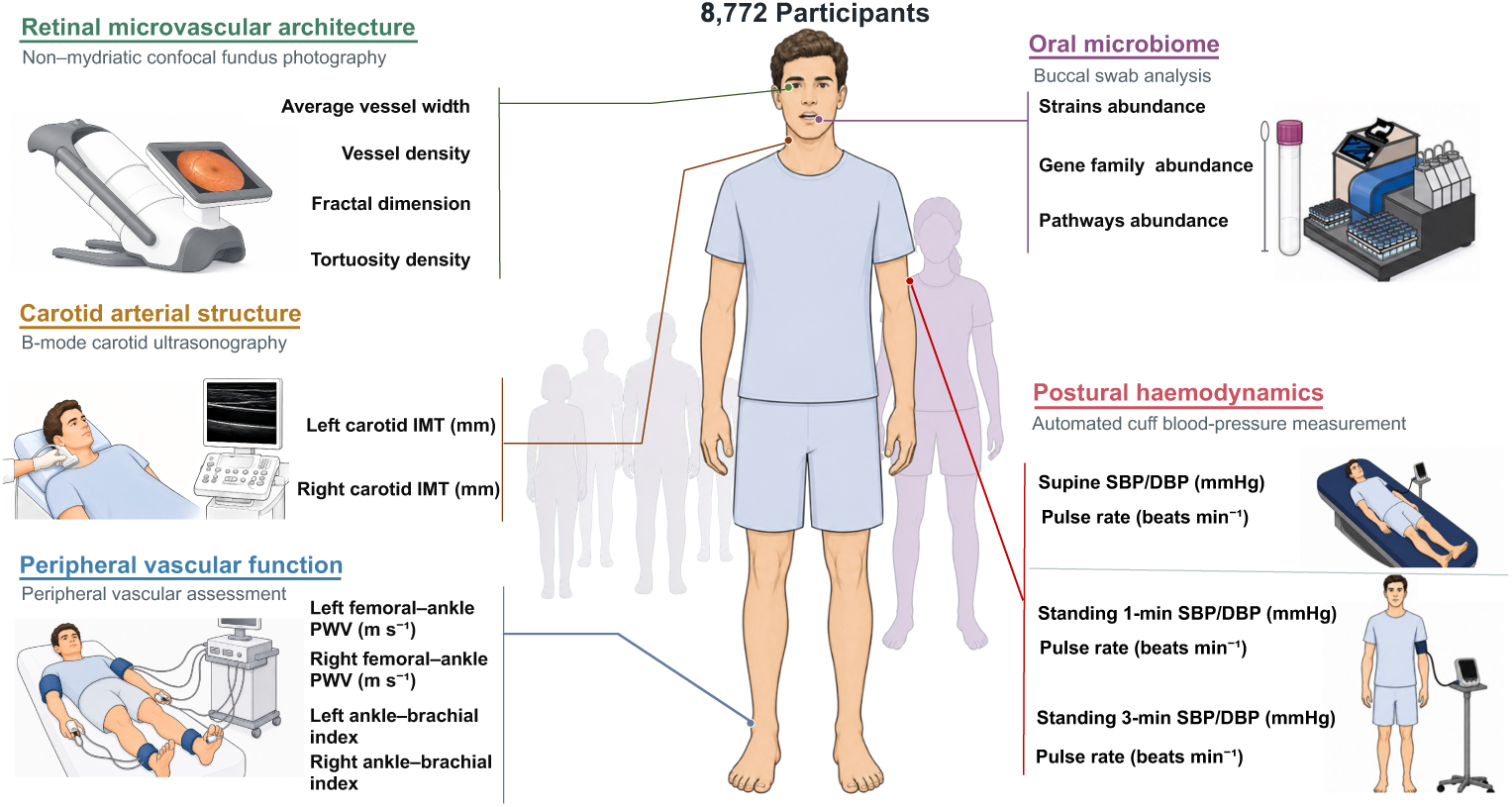
Study overview and vascular phenotyping in the Human Phenotype Project. Oral metagenomic profiles from buccal swabs in 8,772 participants were integrated with 34 vascular phenotypes across four domains. Microbial profiles were characterized at strain, gene-family and pathway levels. IMT, intima–media thickness; PWV, pulse wave velocity; SBP, systolic blood pressure; DBP, diastolic blood pressure.

The association landscape characterized how oral microbial associations varied across vascular phenotypes (Section 2.2). Bilateral and postural comparisons assessed their consistency across sides and haemodynamic states (Sections 2.3 and 2.4), while prioritized feature profiles illustrated the vascular association patterns of individual taxa and functions (Section 2.5). Oral-health adjustment assessed the robustness of these associations to oral-health status (Section 2.6). Comparisons with an independent cohort examined whether selected systolic blood pressure and pulse-rate associations were also observed in another population (Section 2.7).

### 2.2 Oral microbiome associations differ by vascular phenotype and microbial layer

Across 34 vascular phenotypes, we identified 468 significant strain–phenotype associations, 187,914 gene-family–phenotype associations and 759 pathway–phenotype associations (Fig. 2). Overall association densities were 1.76% for strains, 1.55% for gene families and 2.84% for pathways.

**Fig. 2.**
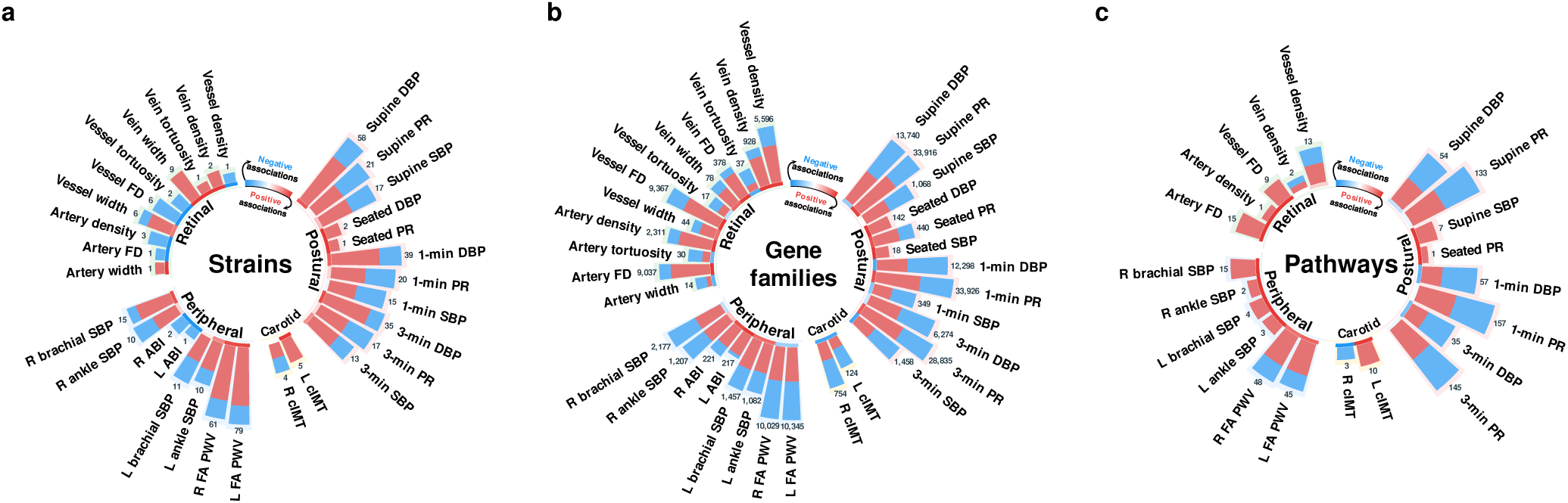
Phenotype-specific distribution of significant oral microbiome associations across microbial feature layers. **a–c**, Numbers of significant positive (red) and negative (blue) associations for strains (**a**), gene families (**b**) and microbial pathways (**c**), grouped into retinal microvascular architecture, carotid arterial structure, peripheral vascular function and postural haemodynamic domains. Numbers adjacent to the bars denote the total number of significant associations for each vascular health phenotype. Significance was defined using Benjamini–Hochberg-adjusted *P <* 0.05 (Methods).

Significant associations for most microbial features were restricted to a single vascular domain. Among the 161 strains, 73,483 gene families and 260 pathways with significant associations, 32.30%, 24.51% and 22.69%, respectively, were associated with at least two domains. Shared strains and pathways mainly linked peripheral vascular function with postural haemodynamics. Gene-family overlap was greatest between postural haemodynamics and retinal microvascular architecture.

Strain-level associations centred on femoral–ankle pulse wave velocity (PWV) and diastolic pressure. Peripheral vascular function had the highest association density (3.02%), followed by postural haemodynamics (2.53%). PWV accounted for 74.07% of peripheral vascular associations, and 95.71% of these were positive. Among postural haemodynamic associations, 56.30% involved diastolic pressure, and 91.79% of these were positive.

Postural haemodynamics showed the highest gene-family association density (3.10%). Pulse rate represented 73.32% of these associations, with positive coefficients in 94.05%. In contrast, most diastolic-pressure and PWV associations were negative (77.03% and 72.37%, respectively).

Almost all retinal gene-family associations were positive (98.96%), with vessel density and fractal dimension accounting for 99.21% of the retinal total. Fractal-dimension associations were more numerous for arteries than veins (9,037 versus 378 gene families). Supine pulse rate shared 2,740 gene families with overall retinal vessel density and 4,975 with overall fractal dimension. During supine assessment and at 1 and 3 min after standing, gene families shared by pulse rate and either retinal trait showed 100% directional concordance, predominantly with positive coefficients.

Pathway association density was highest for postural haemodynamic phenotypes (6.24%). Pulse rate accounted for 74.02% of postural pathway associations. These associations were more balanced in direction than gene-family associations, with 52.98% showing negative coefficients. PWV-related associations made up 79.49% of the peripheral vascular pathway total and were mostly positive (87.10%). The main postural association focus was diastolic pressure for strains and pulse rate for gene families and pathways.

### 2.3 Bilateral concordance and asymmetry in microbiome–vascular associations

Inter-arm systolic pressure differences are associated with cardiovascular risk [11], while unilateral and bilateral low ankle–brachial index (ABI) differ in cardiovascular disease burden [12]. We therefore examined bilateral concordance and associations with bilateral means and asymmetry across five vascular traits. These comprised ABI, femoral–ankle pulse wave velocity (PWV), carotid intima–media thickness (cIMT), ankle pressure and brachial pressure (Fig. 3).

**Fig. 3.**
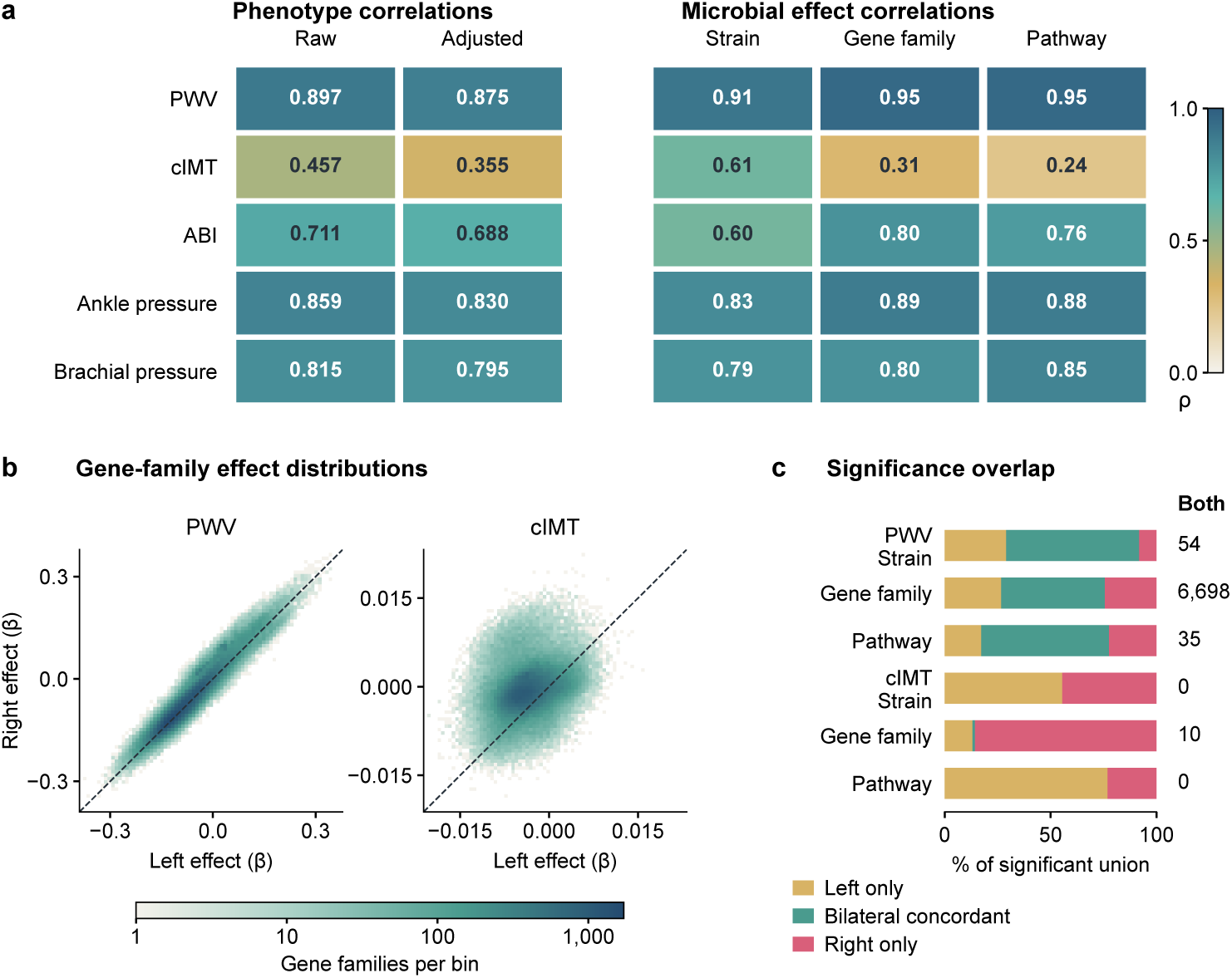
Bilateral phenotype correlations and oral microbiome associations. **a**, Left–right Spearman correlations for vascular phenotypes, before and after adjustment for age, sex and smoking, alongside correlations between microbial effect estimates. **b**, Binned distributions of left- and right-side gene-family effect estimates for PWV and cIMT; dashed lines indicate equality. **c**, Percentages of associations significant on either side that were left only, bilateral with concordant directions, or right only. Labels indicate bilateral concordant counts. Significance was defined using Benjamini–Hochberg-adjusted *P <* 0.05 (Methods). Detailed correlation estimates are provided in Extended Data Table 3.

The five traits differed in their left–right phenotype correlation (Fig. 3a; Extended Data Table 3). After adjustment for age, sex and smoking, correlations were highest for PWV (*ρ* = 0.875), followed by ankle pressure (0.830), brachial pressure (0.795) and ABI (0.688), and lowest for cIMT (0.355). Left–right correlations of gene-family effect estimates showed a similar pattern: 0.95 for PWV, 0.89 for ankle pressure, 0.80 for brachial pressure and ABI, and 0.31 for cIMT. The PWV–cIMT contrast was also present for strains (0.91 versus 0.61) and pathways (0.95 versus 0.24).

Bilateral overlap of significant gene-family associations was greatest for PWV, with 6,698 associations significant on both sides (Fig. 3c). Its significant-count imbalance was 0.02, and the overlap also included 54 strains and 35 pathways. Ankle and brachial pressure shared 681 and 452 gene-family associations, respectively. Overlap remained limited for ABI (40; imbalance 0.01) and cIMT (10; imbalance 0.72). Across all microbial layers, all 7,983 feature–trait pairs significant on both sides had concordant effect directions.

Bilateral means across the five vascular traits were associated with 8,309 gene-family–trait pairs (Methods). PWV accounted for 6,610 associations, followed by brachial pressure (827), ankle pressure (649), cIMT (169) and ABI (54) (Extended Data Table 5).

Absolute-asymmetry models identified 140 gene-family associations for cIMT, 80 for ABI, 60 for PWV, 48 for brachial pressure and 25 for ankle pressure. After adjustment for the bilateral mean, cIMT had 422 associations, whereas the other traits had 12–83 associations (Extended Data Table 5).

Signed left–right difference models identified 311 gene-family associations for brachial pressure, 204 for cIMT, 144 for ABI, 109 for ankle pressure and 52 for PWV (Extended Data Table 5).

Inter-eye concordance of oral microbial associations varied across the 12 retinal traits (Extended Data Table 6). Gene-family effect correlations between eyes were higher for overall vessel density and fractal dimension (*ρ* = 0.854 and 0.804, respectively) than for overall tortuosity density (*ρ* = 0.131). Venous tortuosity density showed weak adjusted inter-eye phenotype correlation (*ρ* = 0.163) and inverse gene-family and pathway effect correlations (*ρ* = *−*0.281 and *−*0.583, respectively).

### 2.4 Oral microbiome associations persist across postural stages

Functional associations with pulse rate showed substantial persistence across supine rest and assessments at 1 and 3 min after standing. Blood pressure and pulse rate were highly correlated across these stages (age-, sex- and smoking-adjusted Spearman’s *ρ* = 0.748–0.899; Extended Data Table 4). Strain and gene-family association counts decreased across postural stages, and pathway counts peaked at 1 min after standing. Strain associations numbered 96 during supine assessment, 74 at 1 min and 65 at 3 min after standing. Gene-family counts were 48,724, 46,573 and 36,567, respectively. Corresponding pathway counts were 194, 214 and 180.

Most pulse-rate associations at the gene-family and pathway levels were shared by both standing stages. Among gene families associated with pulse rate at any stage, 25,513 of 43,805 (58.2%) were significant at both standing stages. Of these, 21,655 were also significant during supine rest, and 96.3% of this all-stage subset had positive coefficients. Among pathways, 134 of 172 (77.9%) were significant at both standing stages. Most were already significant during supine rest (121 of 134). This all-stage pathway subset included both directions, with 72 of 121 (59.5%) showing negative coefficients (Fig. 4). Strain associations with diastolic pressure also persisted across stages. Of 64 strains associated at any stage, 29 (45.3%) were significant at both standing stages, including 28 also significant during supine rest. Twenty-seven of the 29 had positive coefficients at both standing stages (Fig. 4).

**Fig. 4.**
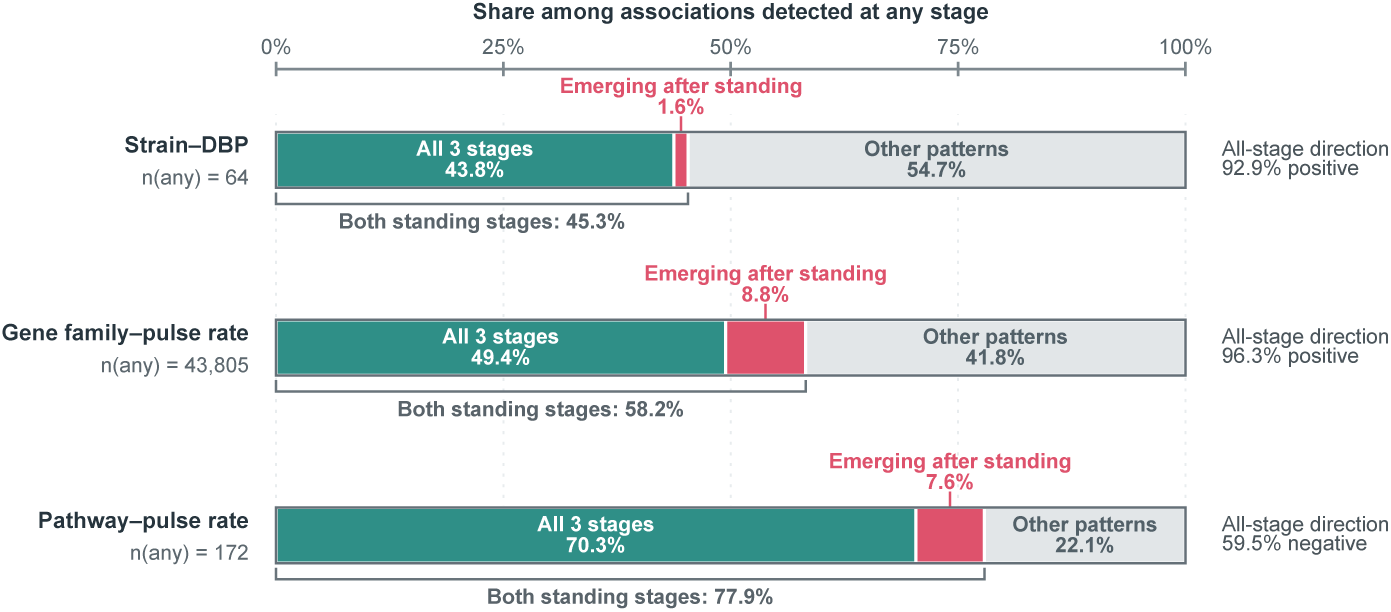
Persistence of oral microbiome associations across postural haemodynamic stages. Bars summarize strain–DBP, gene-family–pulse-rate and pathway–pulse-rate associations during supine rest and at 1 and 3 min after standing. Teal indicates significance at all three stages; rose, both standing stages only; grey, other patterns. Percentages are calculated among associations significant at any stage, denoted by *n*(any). Brackets show the combined proportion significant at both standing stages. Right-hand labels give the predominant effect direction among all-stage associations. Significance was defined as Benjamini–Hochberg-adjusted *P <* 0.05 (Methods). DBP, diastolic blood pressure.

Negative functional associations with diastolic pressure were most numerous at 1 min after standing. Gene-family counts were 10,111 during supine rest, 11,055 at 1 min and 3,834 at 3 min. Corresponding pathway counts were 34, 48 and 28. At 1 min, negative coefficients accounted for 89.9% of significant gene-family associations and 84.2% of significant pathway associations with diastolic pressure.

Effect estimates at 1 and 3 min after standing were strongly correlated across all nine phenotype–microbial-layer combinations (Spearman’s *ρ* = 0.858–0.987). Among 66,110 feature–measure pairs significant at any stage, 66,109 had the same coefficient sign at all three stages. This agreement extended to estimates that did not reach significance.

### 2.5 Prioritized oral microbial features across vascular systems

Prioritization by association breadth and statistical strength within each vascular domain identified 17 strains, 20 gene families and 19 pathways (Methods). Their profiles distinguished shared haemodynamic associations from carotid and retinal patterns (Figs. 5–7).

**Fig. 5.**
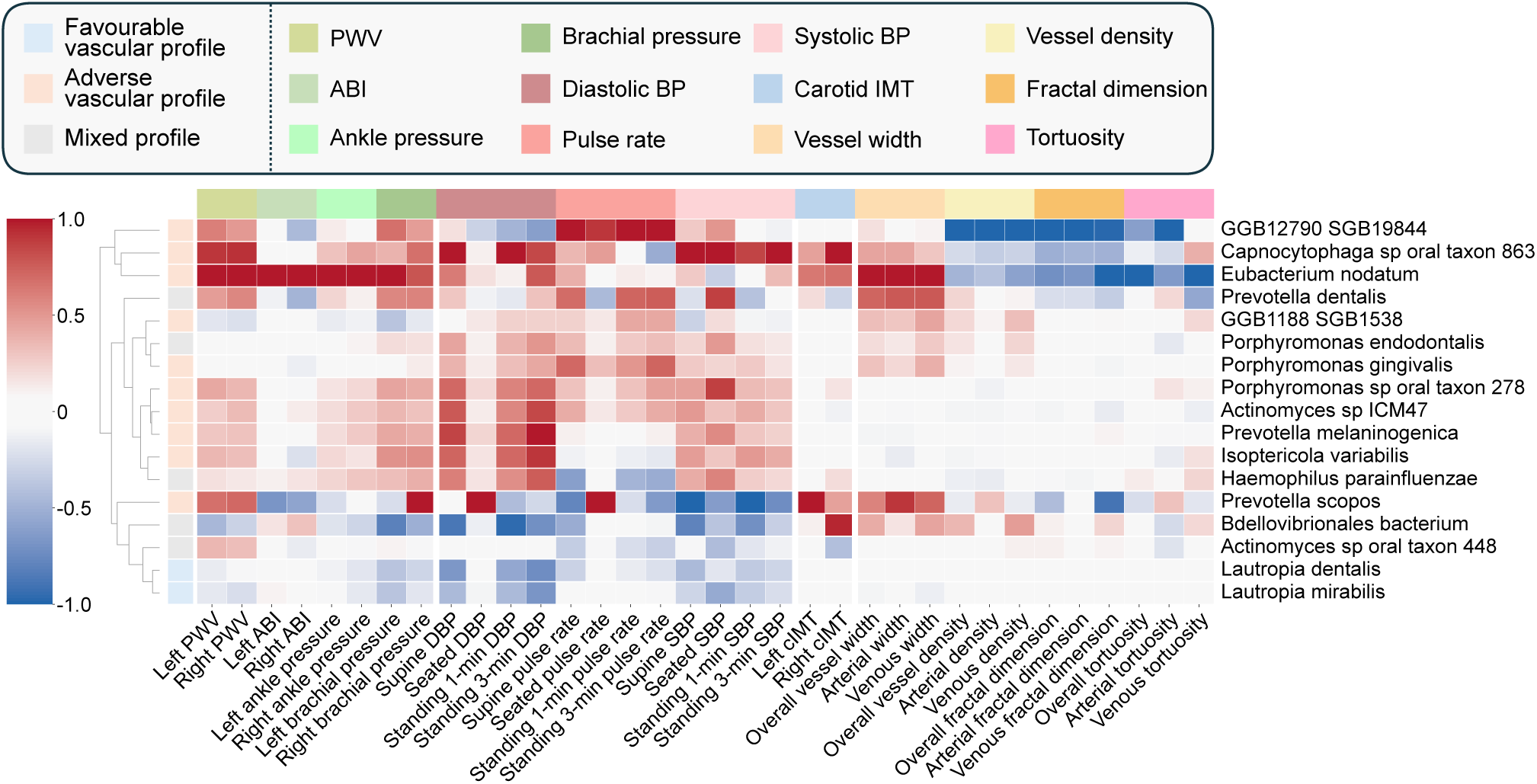
Cross-vascular association profiles of oral microbial strains. Heatmap of coefficients for 17 strains across 34 vascular phenotypes, scaled per phenotype to the maximum absolute value among displayed strains. Absolute scaled coefficients *≤* 0.08 are shown in neutral grey. Colour denotes coefficient direction and relative magnitude, not significance. Top bars indicate phenotype groups; side bars classify significant associations (BH-FDR-adjusted *P <* 0.05; Methods).

**Fig. 6.**
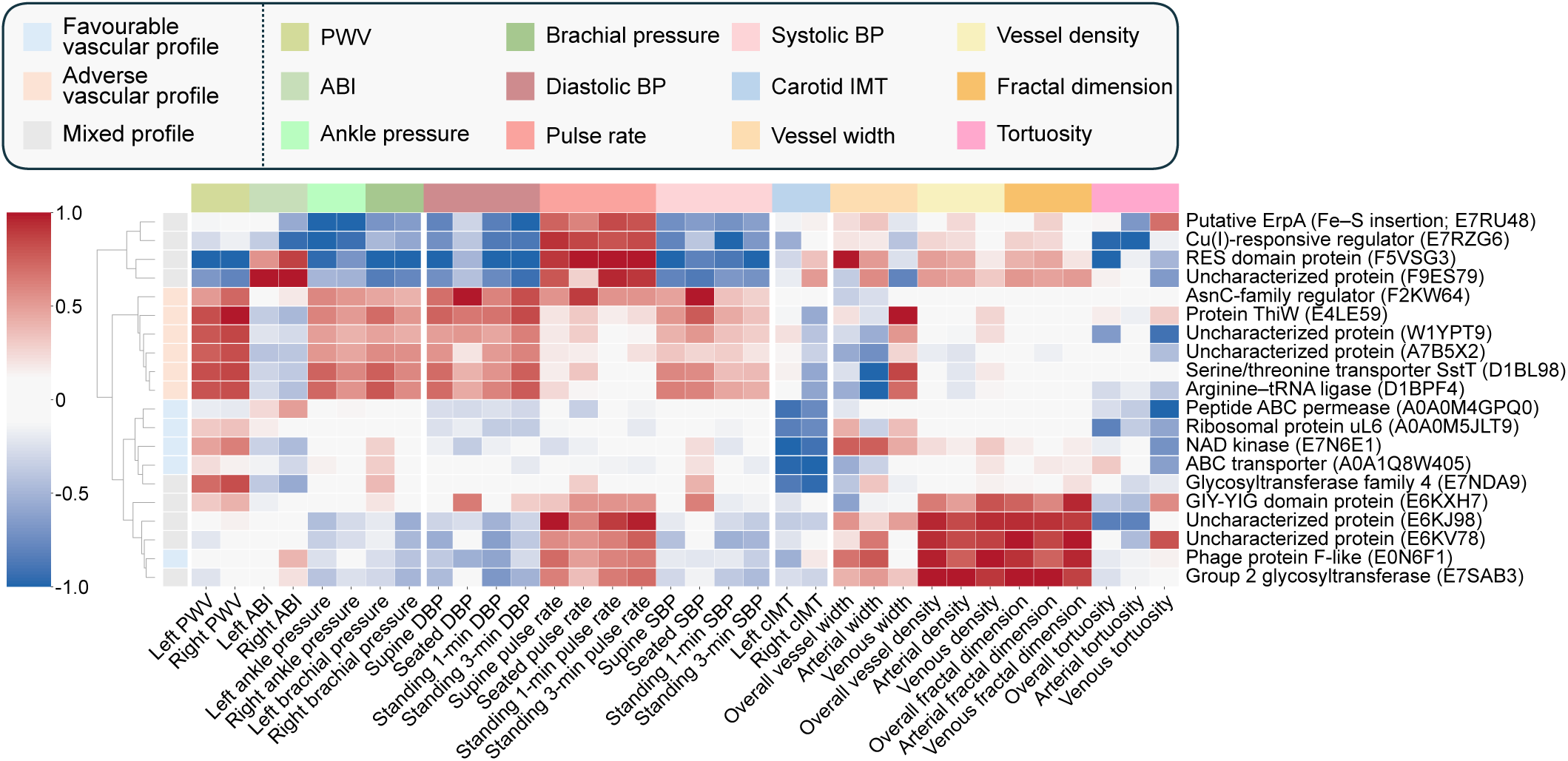
Cross-vascular association profiles of oral microbial gene families. Heatmap of coefficients for 20 UniRef90 gene families across 34 vascular phenotypes, scaled per phenotype to the maximum absolute value among displayed gene families. Absolute scaled coefficients *≤* 0.12 are shown in neutral grey. Colour denotes coefficient direction and relative magnitude, not significance. Top bars indicate phenotype groups; side bars classify significant associations (BH-FDR-adjusted *P <* 0.05; Methods).

**Fig. 7.**
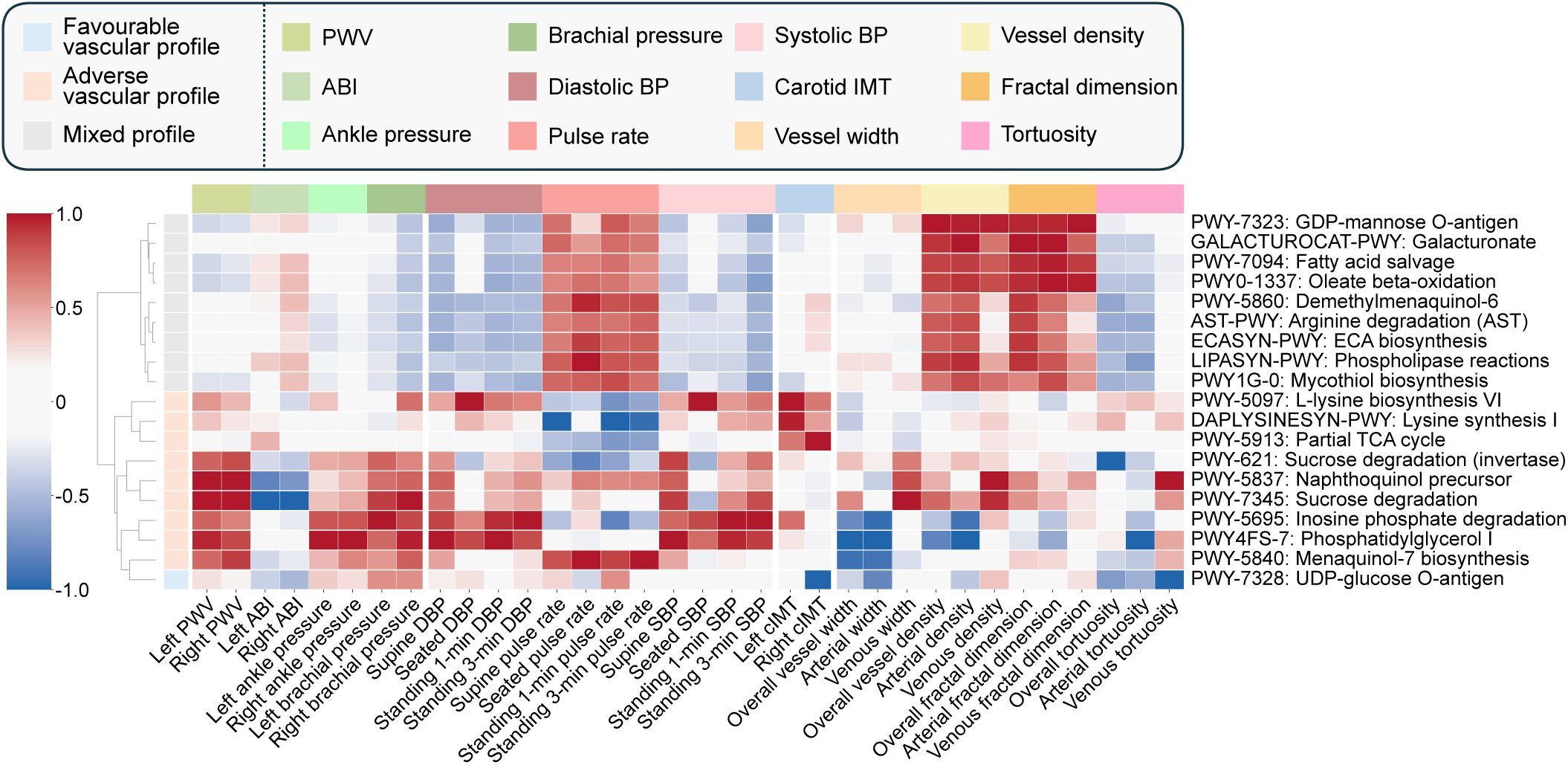
Cross-vascular association profiles of oral microbial pathways. Heatmap of coefficients for 19 MetaCyc pathways across 34 vascular phenotypes, scaled per phenotype to the maximum absolute value among displayed pathways. Absolute scaled coefficients *≤* 0.18 are shown in neutral grey. Colour denotes coefficient direction and relative magnitude, not significance. Top bars indicate phenotype groups; side bars classify significant associations (BH-FDR-adjusted *P <* 0.05; Methods).

#### 2.5.1 Prioritized strains

*Prevotella melaninogenica*, *Actinomyces* sp. ICM47, *Isoptericola variabilis* and *Porphyromonas* sp. oral taxon 278 shared associations with higher bilateral PWV and diastolic pressure (Fig. 5). Their diastolic-pressure associations persisted during supine and both standing assessments. For *P. melaninogenica*, the pressure direction was consistent with an NHANES study linking serum antibodies against this species to higher blood pressure [13].

*Lautropia dentalis* and *Lautropia mirabilis* instead showed lower systolic and diastolic pressure during supine and both standing assessments. *L. mirabilis* was also associated with lower bilateral PWV. A baseline comparison in postmenopausal women reported higher mean *L. mirabilis* abundance in women with normal blood pressure than in those with treated hypertension [6]. *Haemophilus parainfluenzae* combined higher diastolic pressure with lower pulse rate across these stages. Its pressure direction differed from the inverse blood-pressure associations reported for subgingival *H. parainfluenzae* in ORIGINS [14].

Carotid associations separated taxa with otherwise similar haemodynamic profiles. *Capnocytophaga* sp. oral taxon 863 showed higher bilateral PWV and left cIMT; *Eubacterium nodatum* and *Prevotella scopos* also showed higher left cIMT. Previous work linked greater periodontal bacterial burden to greater cIMT [15], providing context for these carotid associations. However, *Actinomyces* sp. oral taxon 448 combined higher bilateral PWV with lower right cIMT. *Bdellovibrionales* bacterium showed the reverse combination: lower left PWV and blood pressure but higher right cIMT.

Retinal profiles distinguished vessel calibre from density and branching complexity. *Porphyromonas gingivalis* and *Porphyromonas endodontalis* shared higher pulse rate and venous vessel width; the latter also showed higher diastolic pressure and venous density. Experimental evidence links *P. gingivalis* outer-membrane vesicles to retinal microvascular injury, including endothelial dysfunction and blood–retinal barrier damage in diabetic models [16]. *Prevotella dentalis* showed wider vessels in overall, arterial and venous measurements, and GGB1188 SGB1538 showed greater overall and venous width. GGB12790 SGB19844 instead showed lower overall and arterial vessel density and fractal dimension.

#### 2.5.2 Prioritized gene families

Amino-acid transport and protein synthesis featured among families associated with higher bilateral PWV, diastolic pressure and brachial pressure (Fig. 6). Serine/threonine transporter SstT represented amino-acid uptake. Greater amino-acid transport potential was also reported in gut metagenomes from patients with atherosclerotic cardiovascular disease [17]. Arginine–tRNA ligase, involved in protein synthesis, shared the HPP haemodynamic pattern, as did protein ThiW and uncharacterized proteins W1YPT9 and A7B5X2.

Families with lower bilateral cIMT included peptide ABC permease, ABC transporter, ribosomal protein uL6 and NAD kinase. Their annotations span transport, protein synthesis and NADP production. Glycosyltransferase family 4 also showed lower bilateral cIMT, but higher bilateral PWV, separating carotid structure from arterial stiffness within one functional profile.

Higher retinal vessel density and fractal dimension across overall, arterial and venous measurements characterized five families. These were group 2 glycosyltransferase, phage protein F-like, a predicted GIY-YIG-domain protein (E6KXH7) and uncharacterized proteins E6KJ98 and E6KV78. E6KJ98 additionally showed higher pulse rate during supine and both standing assessments. E6KXH7 showed higher pulse rate at both standing stages; E6KV78 and group 2 glycosyltransferase did so at 3 min after standing.

A separate group combined lower systolic and diastolic pressure with higher pulse rate during supine and both standing assessments. It included Cu(I)-responsive regulator, putative iron–sulfur cluster insertion protein ErpA, RES-domain protein and uncharacterized protein F9ES79. The RES-domain family also showed lower bilateral PWV. The AsnC-family regulator (F2KW64) had a different profile, with higher bilateral PWV, diastolic pressure and pulse rate. Thus, higher pulse rate accompanied opposing blood-pressure patterns across gene families.

#### 2.5.3 Prioritized pathways

Pathways associated with higher bilateral PWV included two sucrose-degradation routes, anaerobic sucrose degradation (PWY-7345) and the invertase route (PWY-621) (Fig. 7). Phosphatidylglycerol biosynthesis I (PWY4FS-7), naphthoquinol-precursor biosynthesis (PWY-5837) and menaquinol-7 biosynthesis (PWY-5840) shared this stiffness pattern. These annotations span carbon utilization, membrane-lipid synthesis and quinone biosynthesis [18]. Their postural profiles differed: PWY4FS-7 showed higher diastolic pressure, and PWY-5840 higher pulse rate, during supine and both standing assessments.

Higher left cIMT characterized L-lysine biosynthesis I (DAPLYSINESYN-PWY) and VI (PWY-5097). These routes use different branches of the diaminopimelate pathway, which also supplies a peptidoglycan precursor. Their cell-wall biosynthetic context relates to enriched peptidoglycan synthesis genes previously reported in gut metagenomes from patients with symptomatic carotid atherosclerosis [19]. Inosine 5*^′^*-phosphate degradation (PWY-5695) and the partial TCA cycle (PWY-5913) also showed higher left cIMT. The purine-degradation pathway additionally showed higher bilateral PWV and diastolic pressure across all three postural stages.

Lower diastolic pressure and higher pulse rate across supine and both standing assessments characterized arginine degradation via succinyltransferase (AST-PWY), enterobacterial common-antigen biosynthesis (ECASYN-PWY) and mycothiol biosynthesis (PWY1G-0). These pathways represent amino-acid catabolism, cell-envelope synthesis and microbial thiol metabolism, respectively [18].

Demethylmenaquinol-6 biosynthesis (PWY-5860) showed a related profile, with higher pulse rate across all three stages and lower diastolic pressure during supine and 1-min standing assessments. This differed from the higher-PWV profile of the other prioritized quinone-biosynthesis pathways.

Retinal associations brought together lipid turnover and carbohydrate utilization. Phospholipase reactions (LIPASYN-PWY) and D-galacturonate degradation I (GALACTUROCAT-PWY) shared higher overall and arterial fractal dimension, overall vessel density and pulse rate. Fatty acid salvage (PWY-7094) and oleate *β*-oxidation (PWY0-1337) likewise showed higher overall and arterial fractal dimension, accompanied by lower diastolic pressure. Fatty acid salvage recycles degradation intermediates into lipid synthesis [20]; increased fatty-acid degradation potential has also been reported in gut atherosclerotic cardiovascular disease [17]. The two O-antigen precursor pathways differed: GDP-mannose-derived biosynthesis (PWY-7323) combined higher retinal density and fractal dimension with lower diastolic pressure. UDP-glucose-derived biosynthesis (PWY-7328) was associated with lower right cIMT. PWY-7094, PWY0-1337 and PWY-7323 also shared higher pulse rate during supine assessment and at 1 min after standing.

### 2.6 Sensitivity analysis accounting for oral-health status

We assessed sensitivity to oral-health status by adding a soft-tissue inflammation score and a self-reported tooth-mobility score to the primary models (Methods). After adjustment, 357 strain–phenotype, 126,195 gene-family–phenotype and 524 pathway–phenotype associations remained significant (Table 2). These represented 76.28%, 67.16% and 69.04% of the primary associations in the respective microbial layers. All retained associations had the same effect direction in both models.

**Table 2.** Oral microbiome–vascular associations before and after adjustment for soft-tissue inflammation and self-reported tooth mobility. Counts refer to significant feature–phenotype pairs; retained pairs were significant in both models.

| **Microbial layer** | **Vascular domain** | **Primary** | **Adjusted** | **Retained** | **Retention (%)** | **Same direction (%)** |
|---|---|---|---|---|---|---|
| Strain | Peripheral vascular function | 189 | 156 | 149 | 78.84 | 100.00 |
|  | Carotid arterial structure | 9 | 4 | 4 | 44.44 | 100.00 |
|  | Retinal microvascular architecture | 32 | 29 | 26 | 81.25 | 100.00 |
|  | Postural haemodynamics | 238 | 182 | 178 | 74.79 | 100.00 |
|  | Total | 468 | 371 | 357 | 76.28 | 100.00 |
| Gene family | Peripheral vascular function | 26,735 | 24,065 | 19,844 | 74.22 | 100.00 |
|  | Carotid arterial structure | 878 | 305 | 301 | 34.28 | 100.00 |
|  | Retinal microvascular architecture | 27,837 | 25,870 | 22,237 | 79.88 | 100.00 |
|  | Postural haemodynamics | 132,464 | 103,732 | 83,813 | 63.27 | 100.00 |
|  | Total | 187,914 | 153,972 | 126,195 | 67.16 | 100.00 |
| Pathway | Peripheral vascular function | 117 | 73 | 73 | 62.39 | 100.00 |
|  | Carotid arterial structure | 13 | 7 | 6 | 46.15 | 100.00 |
|  | Retinal microvascular architecture | 40 | 19 | 17 | 42.50 | 100.00 |
|  | Postural haemodynamics | 589 | 486 | 428 | 72.67 | 100.00 |
|  | Total | 759 | 585 | 524 | 69.04 | 100.00 |

The proportion of primary associations remaining significant after oral-health adjustment was lowest for cIMT at the strain and gene-family levels. Among primary gene-family associations, 79.88% remained significant for retinal phenotypes, compared with 74.22% for peripheral vascular function, 63.27% for postural haemodynamics and 34.28% for cIMT. Retinal associations also showed higher retention than cIMT associations for strains (81.25% versus 44.44%). Pathway retention was 72.67% for postural haemodynamics, 62.39% for peripheral vascular function, 46.15% for cIMT and 42.50% for retinal phenotypes.

### 2.7 Validation in an independent cohort

Genus-level comparisons with NHANES 2009–2012 supported selected HPP associations with systolic blood pressure and pulse rate (Methods). For systolic blood pressure, *Lautropia*, the single testable candidate in the native-genus analysis, showed a significant negative association in both cohorts. The strain-to-genus analysis identified two significant genera among nine candidates (22.2%): *Lautropia* and *Alloprevotella*, both with consistent negative associations.

For pulse rate, two of four native-genus candidates (50.0%) and four of ten strain-to-genus candidates (40.0%) were significant in NHANES. *Haemophilus* showed a consistent negative association in both analyses. Among the strain-to-genus candidates, *Tannerella* showed consistent positive associations, but *Alloprevotella* had opposite directions between cohorts. *Prevotella* showed opposite directions between cohorts in the native-genus analysis. Its significant HPP strains had both positive and negative associations with pulse rate.

## 3 Discussion

This study shows that oral microbial associations vary across vascular phenotypes and microbial layers. Strain-level associations were most prominent for PWV and diastolic pressure. Functional profiles highlighted pulse rate, PWV and retinal architecture. Taxonomic and functional profiles therefore provide complementary descriptions of the oral–vascular relationship, which become apparent through comparisons across multiple vascular domains.

Most associated microbial features were restricted to one vascular domain, but a subset shared associations across domains. Gene-family overlap was greatest between postural haemodynamics and retinal microvascular architecture. At each stage, gene families shared by pulse rate and retinal vessel density or fractal dimension had concordant association directions. The association landscape therefore combines domain-specific profiles with a shared functional component spanning haemodynamic and microvascular measurements.

Bilateral analyses distinguished shared associations from associations with differences between sides. PWV showed strong left–right concordance and dominated bilateral-mean gene-family associations. cIMT showed lower concordance and the largest number of mean-adjusted absolute-asymmetry associations (Fig. 3a; Extended Data Tables 3 and 5). Bilateral mean and asymmetry analyses highlighted different aspects of the oral microbial association profiles.

The principal haemodynamic associations also extended across postural stages. Strain associations with diastolic pressure and functional associations with pulse rate commonly persisted from supine rest into both standing assessments. Repeatedly detected associations retained their effect directions. This continuity identifies a shared component of the oral microbial association profiles across resting and standing measurements.

Individual feature profiles further showed that vascular associations can differ in direction within the same microbial feature. *H. parainfluenzae* combined higher diastolic pressure with lower pulse rate. The RES-domain gene family showed lower diastolic pressure but higher pulse rate (Figs. 5–7). Interpretation of individual taxa and functions therefore depends on their joint profile across complementary vascular measurements.

Most primary associations remained significant after oral-health adjustment, with unchanged directions among retained associations. Retention varied across vascular domains, with the lowest rates for cIMT at the strain and gene-family levels. Selected associations showed consistent directions between HPP and NHANES, including those of *Lautropia* with systolic blood pressure and *Haemophilus* with pulse rate. Other genera showed directional differences between cohorts. These findings indicate that sensitivity to oral-health adjustment and cross-cohort agreement vary across phenotypes and microbial features.

This study has several limitations. First, the HPP cohort was recruited in Israel, and NHANES validation covered genus-level associations with systolic blood pressure and pulse rate. Second, low-pass metagenomic profiles from buccal swabs reflect a single oral niche [2], and oral-health adjustment relied on self-reported gingival symptoms and tooth mobility. Third, gene-family and pathway profiles depend on metagenomic annotation and reference-database coverage and represent functional potential rather than measured activity. Finally, the cross-sectional design does not establish temporal order or causality. Cardiovascular treatment and shared exposures may influence the associations.

Together, these findings provide a high-resolution map linking oral microbial variation to macrovascular, microvascular and haemodynamic phenotypes. This resource identifies taxonomic and functional candidates for longitudinal and experimental investigation.

## 4 Methods

### 4.1 Study design, participants and ethics

We conducted a cross-sectional analysis nested within the Human Phenotype Project (HPP), a longitudinal deep-phenotyping cohort of community-dwelling adults recruited in Israel [9]. Recruitment for the HPP oral-metagenome cohort took place between January 2019 and April 2025 [21]. The present study comprised 8,772 participants with oral whole-metagenome profiles and vascular health information. The HPP recruits generally healthy adults while allowing common stable conditions. Principal exclusions at enrolment included pregnancy or fertility treatment, frequent hospitalization, unintentional weight loss greater than 5% during the preceding year, previous or active malignancy, and major acute or unstable systemic diseases [9]. Participants reporting oral antibiotic use for gingival or periodontal problems within the previous 3 months were excluded from all oral microbiome analyses (*n* = 10). Analyses used oral microbiome profiles, vascular measurements and covariate data from the same visit.

The HPP was conducted in accordance with the Declaration of Helsinki and was approved by the Weizmann Institute of Science Institutional Review Board (reference no. 2392-4). All participants provided written informed consent. Date of birth and sex were self-reported at registration; no gender variable was available for this analysis.

### 4.2 Oral microbiome sampling, sequencing and preprocessing

Oral samples were collected once at the baseline visit using standardized bilateral buccal-mucosa swabs (Extended Data Fig. 1). Participants refrained from tooth-brushing or antiseptic mouthwash for at least 4 h and from eating for at least 1 h; small amounts of water were permitted. Immediately before sampling, participants rinsed once with a small volume of water and waited 10–15 min. Trained study staff wearing sterile gloves used single-use flocked swabs to rub and rotate along the left and right buccal mucosa with moderate pressure while avoiding the teeth, gingival crevices, tongue dorsum and pooled saliva. Swabs were placed into collection tubes immediately, frozen at *−*80 *^◦^*C within 2 h and transported on dry ice.

DNA extraction and library preparation were performed through the Gencove workflow. Libraries were sequenced at Neogen GeneSeek Laboratories on an Illumina NovaSeq platform using 150-bp paired-end reads. Reads were aligned to the hs37-1kg human reference genome as part of the HPP human-genetics workflow. Non-human reads were recovered from the human-aligned BAM files and converted to FASTQ format. Sequencing adapters and low-quality bases were removed with Trimmomatic [22], and raw and cleaned reads were assessed with FastQC.

Taxonomic profiles were generated with MetaPhlAn 4, which quantified relative abundances from kingdom to strain level [23]. Functional profiles were generated with HUMAnN 3.6 and comprised UniRef90 gene families and MetaCyc microbial pathways [18, 24, 25].

Features with non-zero abundances in at least 200 samples were retained. For each retained feature, the detection threshold was defined as the first percentile of its positive abundances. Zero entries were replaced by half this threshold. Within each microbial layer, the zero-replaced abundances were normalized by their total within each sample. Normalized abundances were multiplied by 10^6^ to obtain parts per million (PPM) and then transformed as log_10_(PPM). Identical preprocessing was applied to strains, gene families and pathways. These processed profiles were used in the association analyses.

### 4.3 Vascular phenotype acquisition and preprocessing

We analysed 34 vascular health phenotypes spanning 4 complementary domains. Peripheral vascular function comprised 8 measurements. Participants were assessed in the supine position using the Falcon system (Viasonix, Israel). Bilateral ankle and brachial systolic pressures were measured using blood-pressure cuffs and photoplethysmographic sensors placed on the corresponding toes and fingers. The ankle–brachial index (ABI) was calculated separately for each side as ankle systolic pressure divided by ipsilateral brachial systolic pressure. Bilateral femoral–ankle pulse wave velocity (PWV) was also recorded.

Postural haemodynamics comprised 12 measurements obtained with an OMRON HEM-RML31 monitor and an appropriately sized upper-arm cuff, preferentially placed on the left arm when feasible. Participants avoided caffeine, exercise and smoking for at least 30 min before assessment. Systolic blood pressure, diastolic blood pressure and pulse rate were measured after 5 min of seated rest, repeated 2 min later, after 5 min of supine rest, and at 1 and 3 min after the participant stood slowly. The present MWAS used the second seated, supine, standing 1-min and standing 3-min measurements.

Carotid arterial structure comprised left and right carotid intima–media thickness (cIMT). Measurements were acquired with a Supersonic Aixplorer MACH 30 ultrasound system (Hologic, USA) and an L10-2 transducer while participants were supine with the head turned away from the examined artery. Intima and media boundaries were traced automatically, and mean cIMT was recorded over a 1-cm plaque-free segment of the far wall on each side.

Retinal microvascular architecture comprised 12 measurements derived from bilateral, non-mydriatic, 45*^◦^* centre-view retinal images acquired with the iCare DRSplus confocal fundus imaging system. Images were processed with an AutoMorph-based deep-learning pipeline for image preprocessing and quality grading, vessel and artery–vein segmentation, optic-disc segmentation and vascular morphology quantification [26]. Average vessel width, vessel density, fractal dimension and tortuosity density were quantified for combined vessels, arteries and veins. For each record, the 12 retinal phenotypes used in the primary analysis were calculated as the arithmetic mean of the corresponding left- and right-eye measurements. All records used to construct these phenotypes had valid measurements from both eyes.

For all domains, phenotype columns were converted to numeric form; values that could not be parsed and non-finite values were treated as missing. For each phenotype, the mean and standard deviation were estimated within the shortest interval containing 95% of non-missing observations. Values more than 8 standard deviations from this mean were excluded. The remaining values were winsorized at 5 standard deviations below and above the same estimated mean. Association models used complete observations for the outcome, microbial feature and prespecified covariates, and missing values were not imputed.

### 4.4 Covariates and primary microbiome-wide association study

For each strain, gene family or pathway, we tested its association with each vascular phenotype using ordinary least-squares regression in statsmodels. Models included processed microbial abundance as the predictor and adjusted for age, sex and smoking status. Age was calculated as the calendar year of oral sampling minus the self-reported birth year. Sex and smoking status were entered as categorical covariates. Each model required at least 50 complete observations for the microbial feature, vascular phenotype and covariates.

Within each microbial layer, the Benjamini–Hochberg procedure was applied jointly to all two-sided microbial-coefficient *P* values across features and the 34 vascular phenotypes. Associations with adjusted *P <* 0.05 were considered statistically significant.

Association density was calculated as the percentage of significant feature–phenotype pairs relative to the reference feature count multiplied by the number of phenotypes summarized. Reference counts were taken from the full HPP oral-metagenome resource.

### 4.5 Paired phenotype correlations

We calculated raw Spearman correlations and residual Spearman correlations adjusted for age, sex and smoking for paired vascular and postural measurements. Each of the 5 bilateral vascular traits used its own paired sample. For systolic pressure, diastolic pressure and pulse rate, comparisons used the participants with measurements at all 3 stages: supine, standing 1 min and standing 3 min. The 95% confidence intervals were estimated using 1,000 record-level bootstrap replicates. Full results are provided in Extended Data Tables 3 and 4.

For the 12 retinal traits, we calculated raw and age-, sex- and smoking-adjusted residual Spearman correlations between paired eyes. Within each microbial layer, we calculated Spearman rank correlations between left- and right-eye regression coefficients across all tested features to quantify microbial effect concordance. Retinal phenotype confidence intervals used 1,000 participant-level bootstrap replicates (Extended Data Table 6).

### 4.6 Bilateral vascular analyses

We examined 5 paired vascular traits: ABI, femoral–ankle PWV, cIMT, ankle systolic pressure and brachial systolic pressure. To summarize the primary unilateral models, left–right effect concordance was quantified using Spearman’s rank correlation between microbial coefficients across all quality-controlled features, irrespective of significance. An association was defined as bilateral concordant when both sides were significant with the same coefficient sign. The significant-count imbalance was calculated as *|N_L_ − N_R_|/*(*N_L_* + *N_R_*).

Gene-family analyses of bilateral means and asymmetry used the same preprocessed abundance matrix as the primary MWAS. For each trait, left, right, mean and asymmetry models used the same records with complete bilateral measurements, microbial abundance and covariates. We derived the following outcomes from the left (*L*) and right (*R*) measurements:

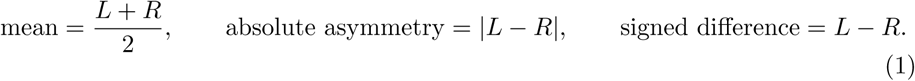

Mean-adjusted absolute-asymmetry models additionally included the bilateral mean as a covariate. All models used ordinary least squares, adjusted for age, categorical sex and categorical smoking status. Models required at least 50 complete observations. For bilateral-mean models, BH-FDR correction pooled all gene-family–trait tests across the five traits. The three asymmetry models used Benjamini-Hochberg correction. Significance was defined as adjusted *P <* 0.05.

### 4.7 Postural haemodynamic persistence analyses

The primary cross-stage analysis included supine, standing 1-min and standing 3-min measurements of systolic pressure, diastolic pressure and pulse rate. The second seated measurement remained part of the overall MWAS but was excluded from the primary persistence analysis because of its lower availability. Stage-specific significance indicators were taken from the primary MWAS, with the same multiple-testing correction and significance threshold (Methods). An association was classified as all-stage persistent if it was significant during supine and both standing stages, standing-emergent persistent if it was not significant during supine but was significant at both standing stages, and both-standing persistent if it belonged to either of these categories. Directional consistency was evaluated both across significant stages and across all three coefficient estimates for feature–measure pairs significant at any stage.

### 4.8 Prioritized cross-vascular microbial features

Microbial features were prioritized separately within each vascular domain and microbial layer. For feature *f* and domain *d*, let *A_fd_* denote the phenotypes significantly associated with that feature in the primary MWAS (Methods). Association breadth and cumulative statistical support were defined as

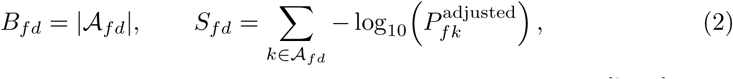

where *B_fd_* is the number of significant phenotype associations and 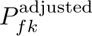 is the adjusted *P* value for feature *f* and phenotype *k*. Features were ranked by decreasing *B_fd_*. Ties were resolved by higher *S_fd_*, then by the smallest adjusted *P* value; feature identifiers determined the order of any remaining ties. The top five eligible features were selected from each domain–layer combination. Features selected in multiple domains were included only once, yielding 17 strains, 20 gene-family candidates and 19 pathways.

For descriptive health-direction profiles, each significant coefficient was oriented using a prespecified vascular-health direction (Extended Data Table 2). A feature was assigned a favourable vascular profile when all classifiable associations aligned with a healthier phenotype direction, an adverse vascular profile when all aligned with a less favourable direction, and a mixed profile when both directions occurred. Ankle pressure and overall retinal vessel width were not assigned a monotonic health direction and did not contribute to this classification.

### 4.9 Oral-health sensitivity analysis

The HPP oral-health questionnaire [21] assessed gingival bleeding (“no”, “rarely”, “often” or “all the time”), gingival abscess or gingivitis (“never”, “rarely” or “often”) and recent tooth mobility (none, slight mobility in a small number of teeth, slight mobility in many teeth or high mobility). We derived two ordinal scores, each ranging from 0 to 2. For valid responses, the soft-tissue inflammation score was 2 for bleeding “all the time” together with abscess or gingivitis “often”; among the remaining combinations, it was 1 if either item was “often”, and 0 otherwise. The self-reported tooth-mobility score was 2 for high mobility, 1 for slight mobility in many teeth, and 0 for no mobility or slight mobility in a small number of teeth.

We refitted the primary linear regression models with additional adjustment for these two scores, alongside age, sex and smoking. Models used complete observations for the outcome, microbial feature and all covariates, with a minimum of 50 observations. Multiple-testing correction and the significance threshold were the same as in the primary MWAS (Methods).

Results were matched between models by microbial feature and vascular phenotype. Retained associations were significant in both models. Retention was the percentage of primary significant associations that were retained. Directional concordance was the percentage of retained associations with the same coefficient sign in both models. These quantities were summarized by microbial layer and vascular domain (Table 2).

### 4.10 External validation in NHANES

We used oral-rinse 16S rRNA gene sequencing data from NHANES 2009–2012 [27]. HPP supine systolic blood pressure and pulse rate were compared with the corresponding NHANES seated measurements [28]. Systolic blood pressure was calculated as the mean of available positive readings. NHANES validation included 7,887 adults aged 18 years or older. Analyses used available outcome measurements and complete covariate and survey-design data.

HPP candidates were selected using two strategies. The native-genus strategy used significant associations from the existing HPP genus-level results. The species/strain-to-genus strategy mapped significant HPP species/strain associations to their annotated genera, retaining one candidate per genus and phenotype. Both strategies used the same multiple-testing correction and significance threshold as the primary MWAS (Methods).

NHANES associations were tested using survey-weighted linear regression adjusted for age, sex and smoking status. The proportion of externally significant associations was calculated among testable candidate genera. Directional concordance was the proportion of these significant associations with matching coefficient signs in HPP and NHANES. For mapped candidates, concordance required all significant HPP features within the genus to share the same sign as the NHANES association.

## Acknowledgements

We thank the participants and research teams of the Human Phenotype Project.

## Funding

No funding was received for this study.

## Author contributions

Haochen Xue designed the study framework. Sibei Chen and Anastasia Godneva performed the data analysis. Yulong Li, Kaiyu Liang, Xinlin Zhuang and Xufan Fan processed the data. Haochen Xue and Imran Razzak wrote the manuscript. Jionglong Su, Sifan Song and Huifa Li reviewed and revised the manuscript. Eran Segal and Imran Razzak supervised the study.

## Competing interests

E.S. is a paid consultant of Pheno.AI. The other authors declare no competing interests.

## Data availability

Data analysed in this study were obtained from the Human Phenotype Project (HPP). Raw oral metagenomic sequencing data generated within the HPP are available through the European Genome–phenome Archive under accession EGAS50000001763. Individual-level HPP oral microbiome and vascular phenotype data are controlled-access data and are available to qualified researchers through the HPP data-access portal (humanphenotypeproject.org/data-access), subject to approval and the applicable data-use agreement. Researchers seeking access should contact for application instructions. The NHANES 2009–2012 data used for external validation are available from the US National Center for Health Statistics (wwwn.cdc.gov/nchs/nhanes/). Access to restricted participant-level NHANES microbiome files, where required, is governed by the NCHS Research Data Center application process (cdc.gov/rdc).

## Code availability

The code is available in the public GitHub repository github.com/haochen-MBZUAI/HPP-Oral-Cardiovascular.

---

**Extended Data Fig. 1.**
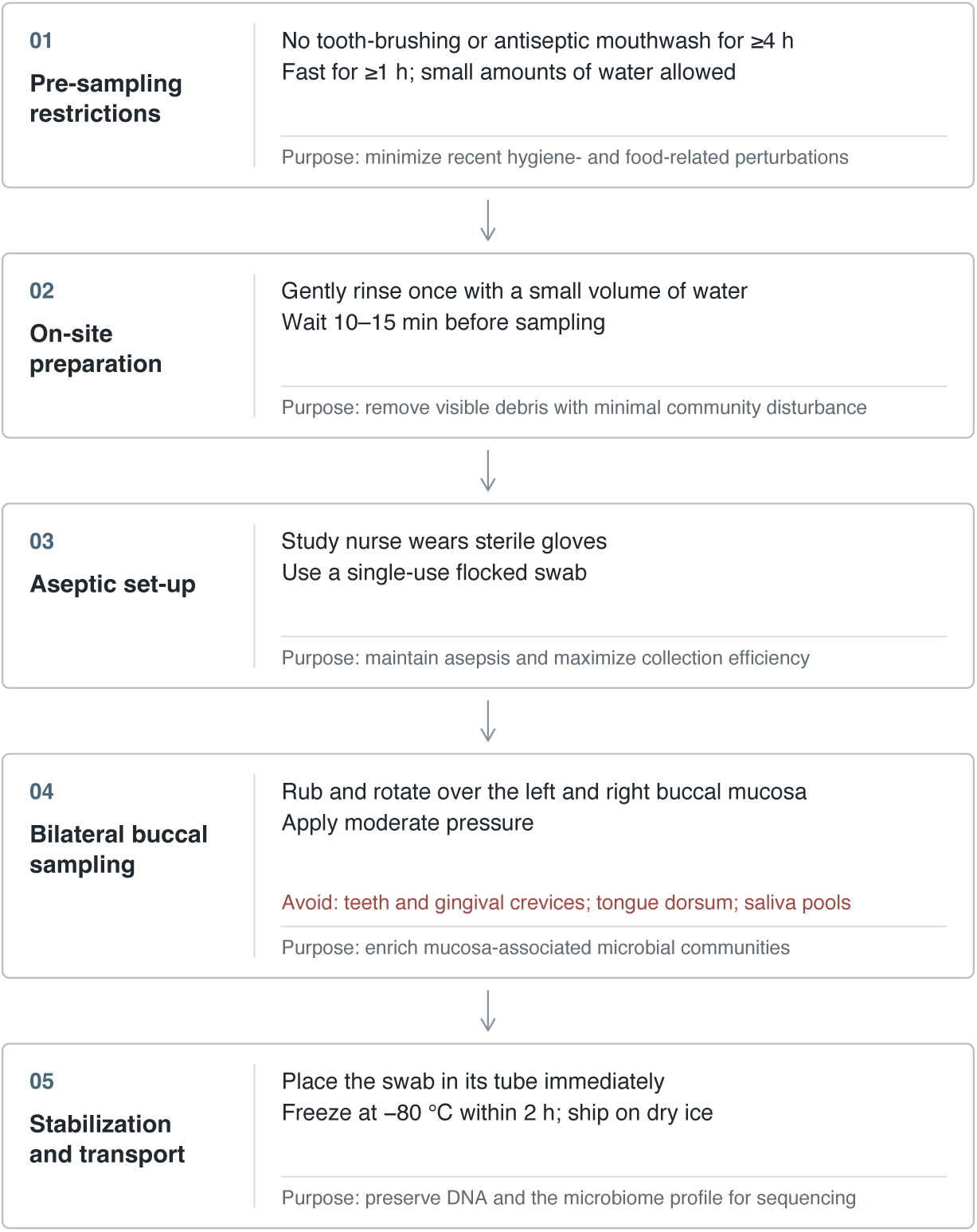
Standardized buccal-swab sampling workflow. The 5-stage protocol covers pre-sampling restrictions, on-site preparation, aseptic set-up, bilateral buccal sampling, and sample stabilization and transport.

**Extended Data Table 1:** Summary statistics for 34 vascular phenotypes, overall and by sex. Values are mean (s.d.).

| **Vascular phenotype** |  | **All** | **Male** | **Female** |
|---|---|---|---|---|
| Participants |  | *N* = 8,772 | *N* = 4,198 | *N* = 4,574 |
| **Peripheral vascular function** |  |  |  |  |
| Ankle–brachial index | Left | 1.128 (0.140) | 1.162 (0.135) | 1.097 (0.137) |
|  | Right | 1.126 (0.145) | 1.162 (0.136) | 1.092 (0.144) |
| Femoral–ankle PWV (m s<sup>−1</sup>) | Left | 8.066 (1.750) | 8.606 (1.661) | 7.574 (1.682) |
|  | Right | 8.047 (1.798) | 8.656 (1.737) | 7.489 (1.668) |
| Ankle SBP (mmHg) | Left | 133.735 (22.517) | 139.492 (21.565) | 128.446 (22.074) |
|  | Right | 133.511 (23.249) | 139.549 (21.776) | 127.960 (23.180) |
| Brachial SBP (mmHg) | Left | 115.815 (19.263) | 117.565 (18.249) | 114.215 (20.014) |
|  | Right | 114.879 (19.337) | 116.394 (18.082) | 113.485 (20.327) |
| **Postural haemodynamics** |  |  |  |  |
| Supine | SBP (mmHg) | 119.256 (14.930) | 125.270 (13.178) | 113.880 (14.344) |
|  | DBP (mmHg) | 76.907 (8.892) | 78.454 (8.740) | 75.524 (8.799) |
|  | Pulse rate (beats min<sup>−1</sup>) | 62.228 (9.707) | 60.948 (10.005) | 63.372 (9.285) |
| Seated, second measurement | SBP (mmHg) | 116.437 (15.249) | 121.133 (13.347) | 111.923 (15.602) |
|  | DBP (mmHg) | 77.439 (9.627) | 79.027 (9.253) | 75.914 (9.738) |
|  | Pulse rate (beats min<sup>−1</sup>) | 65.744 (10.322) | 64.035 (10.754) | 67.387 (9.613) |
| Standing, 1 min | SBP (mmHg) | 116.915 (15.886) | 123.321 (14.468) | 111.176 (14.875) |
|  | DBP (mmHg) | 82.081 (9.457) | 83.806 (9.288) | 80.536 (9.340) |
|  | Pulse rate (beats min<sup>−1</sup>) | 73.518 (12.083) | 71.740 (12.443) | 75.111 (11.521) |
| Standing, 3 min | SBP (mmHg) | 117.697 (15.476) | 123.791 (14.089) | 112.229 (14.599) |
|  | DBP (mmHg) | 82.677 (9.451) | 84.552 (9.177) | 80.995 (9.376) |
|  | Pulse rate (beats min<sup>−1</sup>) | 72.818 (11.375) | 71.238 (11.755) | 74.237 (10.829) |
| **Carotid arterial structure** |  |  |  |  |
| cIMT (mm) | Left | 0.609 (0.122) | 0.616 (0.132) | 0.602 (0.111) |
|  | Right | 0.576 (0.111) | 0.575 (0.114) | 0.576 (0.107) |
| **Retinal microvascular architecture** |  |  |  |  |
| Combined vessels | Average vessel width | 16,524.307 (965.118) | 16,260.406 (922.161) | 16,768.130 (939.601) |
|  | Vessel density | 0.080 (0.006) | 0.080 (0.006) | 0.080 (0.007) |
|  | Fractal dimension | 1.544 (0.018) | 1.547 (0.017) | 1.541 (0.018) |
|  | Tortuosity density | 0.653 (0.023) | 0.650 (0.022) | 0.655 (0.024) |
| Arteries | Average vessel width | 18,289.447 (1,285.231) | 18,039.052 (1,277.363) | 18,520.791 (1,248.824) |
|  | Vessel density | 0.039 (0.005) | 0.039 (0.004) | 0.039 (0.005) |
|  | Fractal dimension | 1.353 (0.024) | 1.356 (0.023) | 1.350 (0.024) |
|  | Tortuosity density | 0.697 (0.033) | 0.693 (0.032) | 0.701 (0.034) |
| Veins | Average vessel width | 19,398.530 (1,253.145) | 19,180.173 (1,228.002) | 19,600.273 (1,242.496) |
|  | Vessel density | 0.050 (0.004) | 0.050 (0.004) | 0.050 (0.004) |
|  | Fractal dimension | 1.399 (0.018) | 1.401 (0.018) | 1.396 (0.018) |
|  | Tortuosity density | 0.706 (0.025) | 0.704 (0.024) | 0.708 (0.025) |

**Extended Data Table 2:**
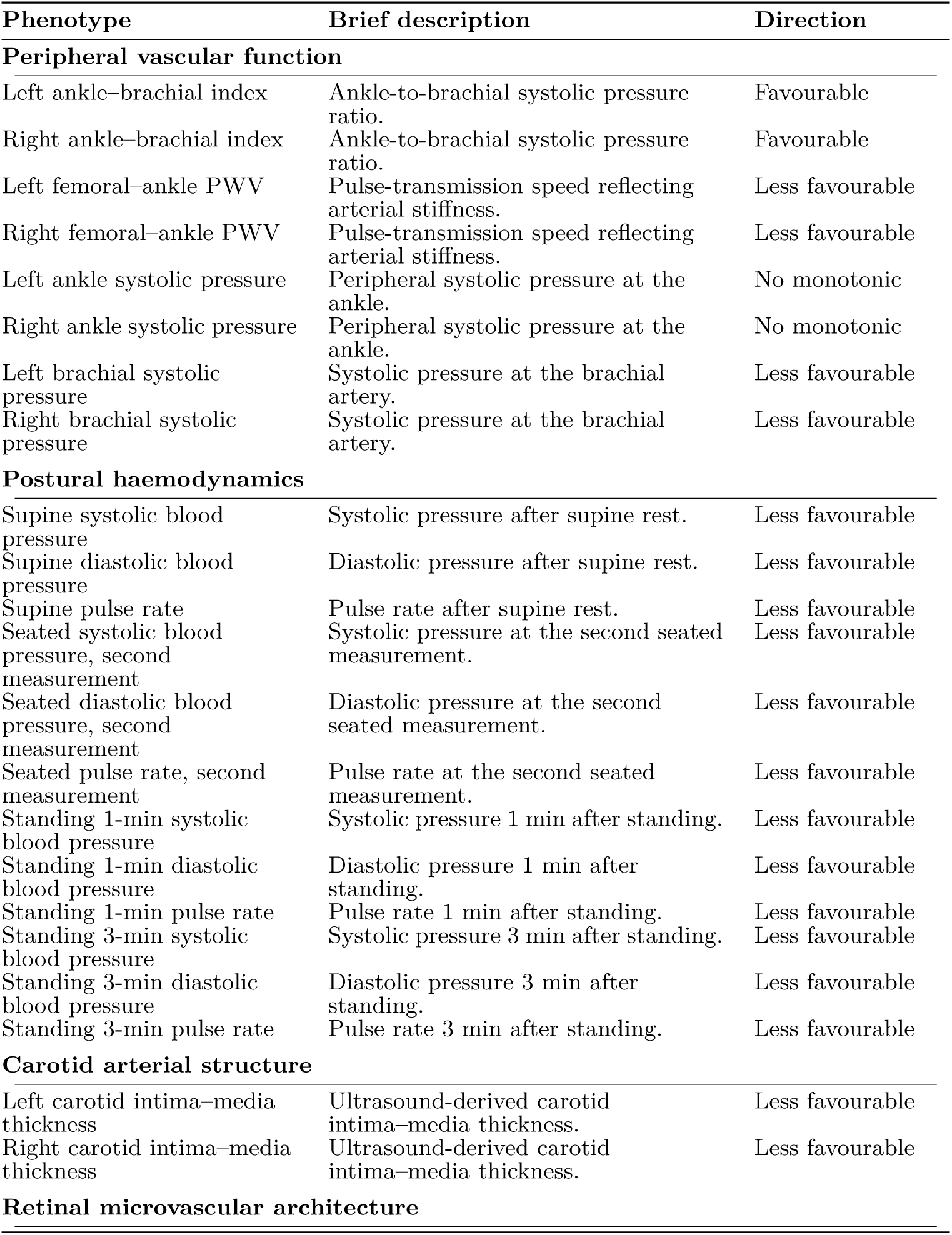
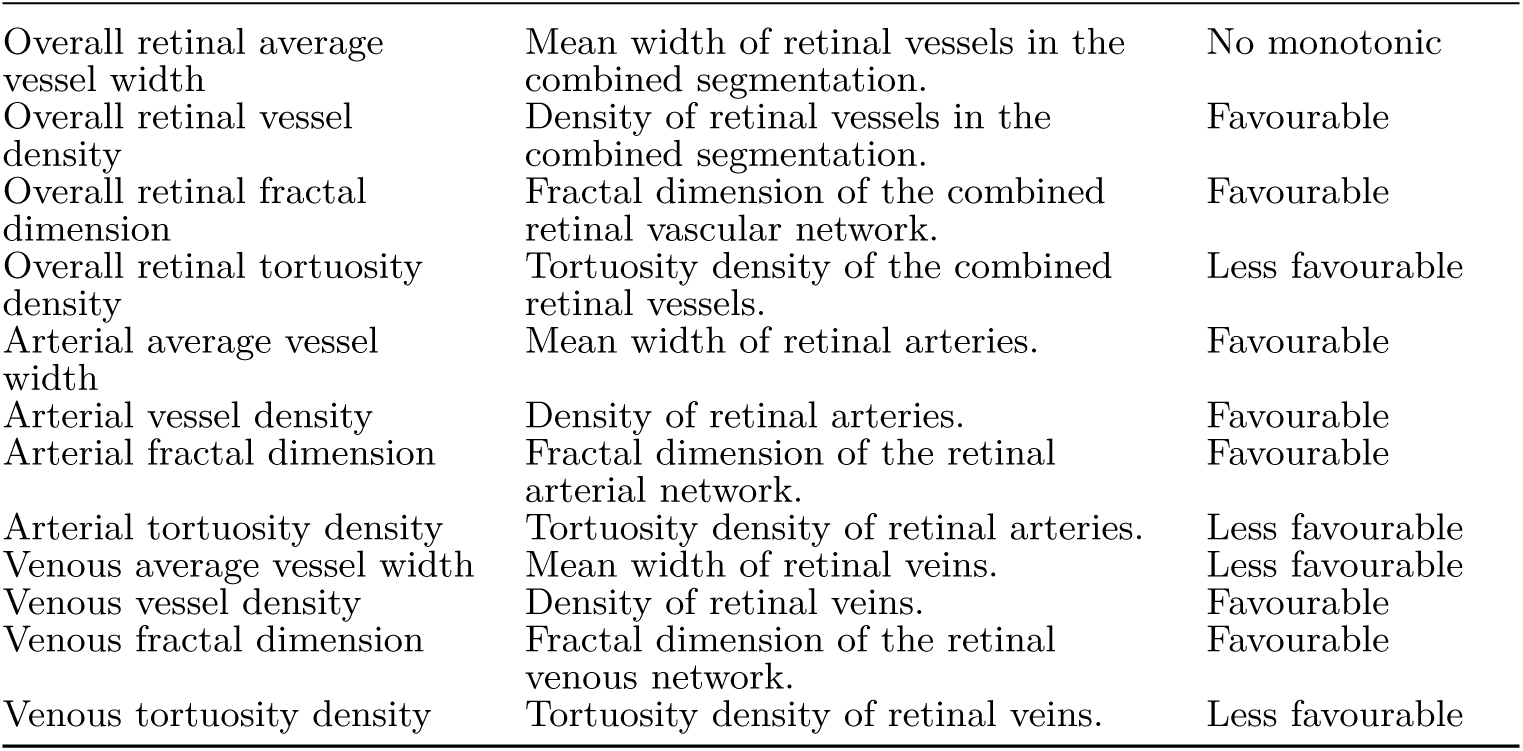
Vascular phenotype definitions and directions used for microbial association profiles. The direction column prespecifies how a higher phenotype value was interpreted for vascular health; phenotypes without a monotonic direction were excluded from directional classification.

| **Phenotype** | **Brief description** | **Direction** |
|---|---|---|
| **Peripheral vascular function** |  |  |
| Left ankle–brachial index | Ankle-to-brachial systolic pressure ratio. | Favourable |
| Right ankle–brachial index | Ankle-to-brachial systolic pressure ratio. | Favourable |
| Left femoral–ankle PWV | Pulse-transmission speed reflecting arterial stiffness. | Less favourable |
| Right femoral–ankle PWV | Pulse-transmission speed reflecting arterial stiffness. | Less favourable |
| Left ankle systolic pressure | Peripheral systolic pressure at the ankle. | No monotonic |
| Right ankle systolic pressure | Peripheral systolic pressure at the ankle. | No monotonic |
| Left brachial systolic pressure | Systolic pressure at the brachial artery. | Less favourable |
| Right brachial systolic pressure | Systolic pressure at the brachial artery. | Less favourable |
| **Postural haemodynamics** |  |  |
| Supine systolic blood pressure | Systolic pressure after supine rest. | Less favourable |
| Supine diastolic blood pressure | Diastolic pressure after supine rest. | Less favourable |
| Supine pulse rate | Pulse rate after supine rest. | Less favourable |
| Seated systolic blood pressure, second measurement | Systolic pressure at the second seated measurement. | Less favourable |
| Seated diastolic blood pressure, second measurement | Diastolic pressure at the second seated measurement. | Less favourable |
| Seated pulse rate, second measurement | Pulse rate at the second seated measurement. | Less favourable |
| Standing 1-min systolic blood pressure | Systolic pressure 1 min after standing. | Less favourable |
| Standing 1-min diastolic blood pressure | Diastolic pressure 1 min after standing. | Less favourable |
| Standing 1-min pulse rate | Pulse rate 1 min after standing. | Less favourable |
| Standing 3-min systolic blood pressure | Systolic pressure 3 min after standing. | Less favourable |
| Standing 3-min diastolic blood pressure | Diastolic pressure 3 min after standing. | Less favourable |
| Standing 3-min pulse rate | Pulse rate 3 min after standing. | Less favourable |
| **Carotid arterial structure** |  |  |
| Left carotid intima–media thickness | Ultrasound-derived carotid intima–media thickness. | Less favourable |
| Right carotid intima–media thickness | Ultrasound-derived carotid intima–media thickness. | Less favourable |
| **Retinal microvascular architecture** |  |  |
| Overall retinal average vessel width | Mean width of retinal vessels in the combined segmentation. | No monotonic |
| Overall retinal vessel density | Density of retinal vessels in the combined segmentation. | Favourable |
| Overall retinal fractal dimension | Fractal dimension of the combined retinal vascular network. | Favourable |
| Overall retinal tortuosity density | Tortuosity density of the combined retinal vessels. | Less favourable |
| Arterial average vessel width | Mean width of retinal arteries. | Favourable |
| Arterial vessel density | Density of retinal arteries. | Favourable |
| Arterial fractal dimension | Fractal dimension of the retinal arterial network. | Favourable |
| Arterial tortuosity density | Tortuosity density of retinal arteries. | Less favourable |
| Venous average vessel width | Mean width of retinal veins. | Less favourable |
| Venous vessel density | Density of retinal veins. | Favourable |
| Venous fractal dimension | Fractal dimension of the retinal venous network. | Favourable |
| Venous tortuosity density | Tortuosity density of retinal veins. | Less favourable |

**Extended Data Table 3:**
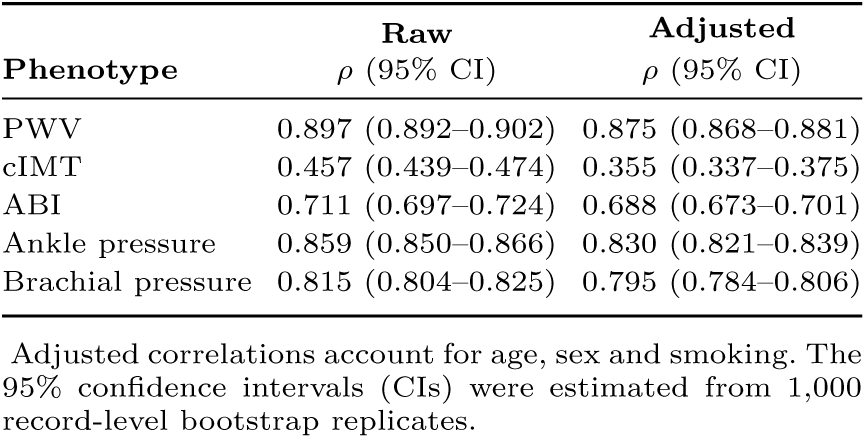
Left–right correlations of bilateral vascular phenotypes.

| **Phenotype** | **Raw**<br>*ρ* (95% CI) | **Adjusted**<br>*ρ* (95% CI) |
|---|---|---|
| PWV | 0.897 (0.892–0.902) | 0.875 (0.868–0.881) |
| cIMT | 0.457 (0.439–0.474) | 0.355 (0.337–0.375) |
| ABI | 0.711 (0.697–0.724) | 0.688 (0.673–0.701) |
| Ankle pressure | 0.859 (0.850–0.866) | 0.830 (0.821–0.839) |
| Brachial pressure | 0.815 (0.804–0.825) | 0.795 (0.784–0.806) |

Adjusted correlations account for age, sex and smoking. The 95% confidence intervals (CIs) were estimated from 1,000 record-level bootstrap replicates.

**Extended Data Table 4:**
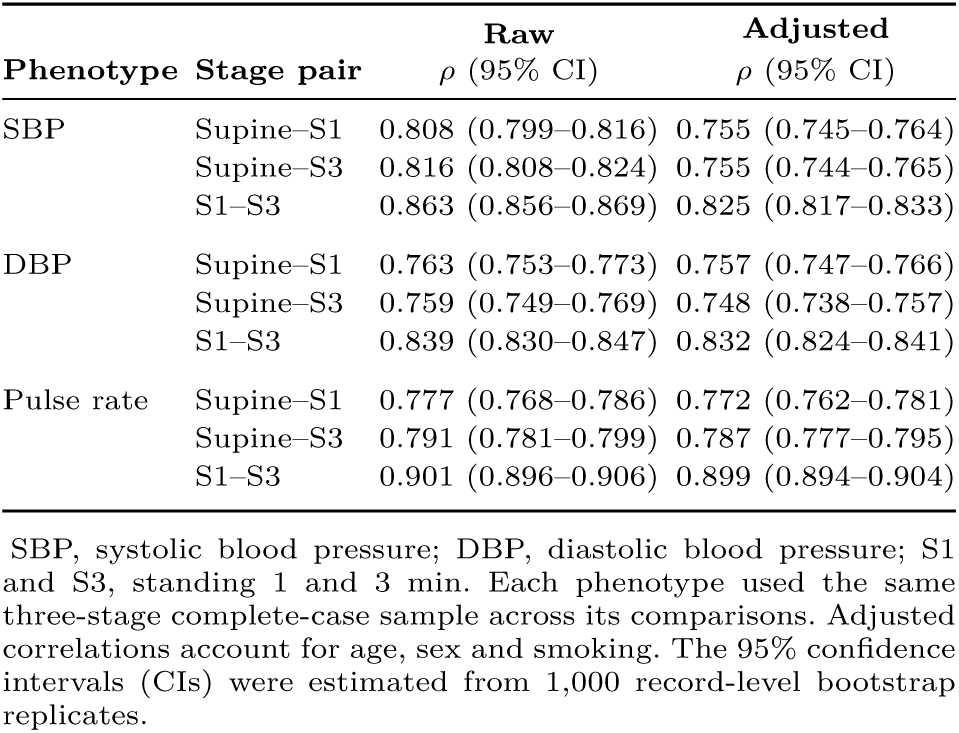
Correlations between postural haemodynamic measurements.

| **Phenotype** | **Stage pair** | **Raw**<br>*ρ* (95% CI) | **Adjusted**<br>*ρ* (95% CI) |
|---|---|---|---|
| SBP | Supine–S1 | 0.808 (0.799–0.816) | 0.755 (0.745–0.764) |
|  | Supine–S3 | 0.816 (0.808–0.824) | 0.755 (0.744–0.765) |
|  | S1–S3 | 0.863 (0.856–0.869) | 0.825 (0.817–0.833) |
| DBP | Supine–S1 | 0.763 (0.753–0.773) | 0.757 (0.747–0.766) |
|  | Supine–S3 | 0.759 (0.749–0.769) | 0.748 (0.738–0.757) |
|  | S1–S3 | 0.839 (0.830–0.847) | 0.832 (0.824–0.841) |
| Pulse rate | Supine–S1 | 0.777 (0.768–0.786) | 0.772 (0.762–0.781) |
|  | Supine–S3 | 0.791 (0.781–0.799) | 0.787 (0.777–0.795) |
|  | S1–S3 | 0.901 (0.896–0.906) | 0.899 (0.894–0.904) |

SBP, systolic blood pressure; DBP, diastolic blood pressure; S1 and S3, standing 1 and 3 min. Each phenotype used the same three-stage complete-case sample across its comparisons. Adjusted correlations account for age, sex and smoking. The 95% confidence intervals (CIs) were estimated from 1,000 record-level bootstrap replicates.

**Extended Data Table 5:** Gene-family associations with bilateral means and asymmetry.

| **Phenotype** | **Bilateral mean** | **Absolute asymmetry** | **Signed difference** | **Mean-adjusted absolute asymmetry** |
|---|---|---|---|---|
| ABI | 54 | 80 | 144 | 83 |
| PWV | 6,610 | 60 | 52 | 12 |
| cIMT | 169 | 140 | 204 | 422 |
| Ankle pressure | 649 | 25 | 109 | 24 |
| Brachial pressure | 827 | 48 | 311 | 60 |

Counts denote significant gene-family–trait associations. Signed differences were defined as *L*−*R*. Mean-adjusted models additionally included (*L*+*R*)/2. Bilateral means used BH-FDR correction across all gene-family–trait tests.

**Extended Data Table 6:** Inter-eye phenotype correlations and oral microbial effect concordance.

|  | **Phenotype correlation** |  | **Microbial effect correlation** |  |  |
| **Metric** | **Raw**<br>*ρ* (95% CI) | **Adjusted**<br>*ρ* (95% CI) | **Strain** | **Gene family** | **Pathway** |
|---|---|---|---|---|---|
| **Overall vessels** |  |  |  |  |  |
| Vessel density | 0.750 (0.736–0.765) | 0.736 (0.722–0.751) | 0.803 | 0.854 | 0.923 |
| Fractal dimension | 0.708 (0.693–0.723) | 0.669 (0.650–0.686) | 0.728 | 0.804 | 0.874 |
| Average width | 0.586 (0.567–0.605) | 0.557 (0.534–0.577) | 0.420 | 0.368 | 0.298 |
| Tortuosity density | 0.308 (0.285–0.333) | 0.297 (0.272–0.323) | 0.370 | 0.131 | 0.003 |
| **Arteries** |  |  |  |  |  |
| Vessel density | 0.713 (0.697–0.729) | 0.702 (0.686–0.718) | 0.627 | 0.861 | 0.883 |
| Fractal dimension | 0.579 (0.558–0.597) | 0.568 (0.548–0.589) | 0.394 | 0.743 | 0.781 |
| Average width | 0.686 (0.670–0.703) | 0.663 (0.647–0.680) | 0.502 | 0.316 | 0.239 |
| Tortuosity density | 0.280 (0.254–0.306) | 0.271 (0.244–0.296) | 0.291 | 0.374 | 0.148 |
| **Veins** |  |  |  |  |  |
| Vessel density | 0.676 (0.659–0.692) | 0.672 (0.655–0.687) | 0.739 | 0.802 | 0.887 |
| Fractal dimension | 0.566 (0.547–0.585) | 0.544 (0.522–0.564) | 0.577 | 0.528 | 0.460 |
| Average width | 0.564 (0.541–0.584) | 0.553 (0.532–0.572) | 0.424 | 0.534 | 0.599 |
| Tortuosity density | 0.170 (0.146–0.197) | 0.163 (0.138–0.190) | 0.187 | −0.281 | −0.583 |

All correlations are Spearman correlations; adjusted phenotype estimates account for age, sex and smoking. Confidence intervals used 1,000 participant-level bootstrap replicates. Effect correlations use features with paired-eye estimates.

